# Analysis of brain neurogenesis in a novel mouse model of spina bifida and Chiari II malformation

**DOI:** 10.64898/2026.11.26.769464

**Authors:** Gwen Tanujaya, Maryam Clark, Nicholas D.E. Greene, Nicoletta Kessaris, Andrew J. Copp

## Abstract

Spina bifida is a birth defect caused by failed neural tube closure during early embryonic development, of which open spina bifida (SB; myelomeningocele) is the most common form. Around 90% of SB cases co-present with the Chiari II malformation, hallmarked by cerebellar vermis and brainstem herniation through the foramen magnum. Although they frequently occur together, the mechanistic link between SB and Chiari II has, until recently, remained poorly understood. However, using a novel SB-Chiari II mouse model with a genetically wild-type head but SB-affected lower body (*Cdx2^Cre/+^;Pax3^fl/f^*^l^), we demonstrated that Chiari II arises secondary to SB. In addition to hindbrain herniation, the mutant mice exhibit cortical thinning, ventricular zone thickening, cortical neuron heterotopia, and callosal and hippocampal dysgenesis. These findings suggest abnormal neurogenesis and/or neuronal migration in SB-Chiari II brains and, in the present study, we investigated whether brain neurogenesis is disrupted in SB-Chiari II. Cell proliferation and cell cycle dynamics were assessed in the cortex and medial ganglionic eminences (MGEs) of E11.5 control and *Cdx2^Cre/+^;Pax3^fl/fl^* embryos, while cell cycle exit was examined in the MGEs of E12.5 control and *Cdx2^Cre/+^;Pax3^fl/fl^* embryos. Early neurogenesis appears to proceed normally in SB-Chiari II MGEs, with no significant differences in cell cycle dynamics or cell cycle exit fraction compared to control MGEs. Early cortical neurogenesis also appears largely preserved, although non-significant trends towards increased mitotic index in the SB-Chiari II cortices suggest that alterations in cortical cell cycle dynamics may yet to be fully established at this early stage and should also be examined at later stages. We conclude that early brain neurogenesis is not grossly disrupted in SB-Chiari II forebrains and is unlikely to fully account for the higher (supratentorial) brain defects seen in Chiari II.

## INTRODUCTION

Spina bifida is a congenital defect caused by failed neural tube closure during early embryonic development, of which open spina bifida (SB; myelomeningocele) is the most common form. Around 90% of SB cases co-present with the Chiari II malformation, hallmarked by cerebellar vermis and brainstem herniation through the foramen magnum (Copp et al., 2015). Chiari II is a global brain syndrome, also involving medullary kinking and supratentorial defects such as callosal dysgenesis, cortical neuron heterotopia, enlarged massa intermedia, tectal beaking, and third ventricle compression (McLone and Dias, 2003). Notably, Chiari II is a cause of mortality in very young SB patients, as the resulting hindbrain compression can cause life-threatening respiratory difficulties (e.g. inspiratory stridor, prolonged expiratory apnoea with cyanosis (PEAC)) and airway protection problems (e.g. aspiration, nasal regurgitation, impaired gag reflex, choking). Chiari II is also chronically associated with hydrocephalus due to impaired CSF flow at the fourth ventricle, leading to various motor and cognitive deficits (Stevenson, 2004; Copp et al., 2015).

### Relationship of spina bifida and Chiari II malformation

Despite their frequent co-occurrence, the causal relationship between SB and Chiari II has long remained unclear. The ‘unified’ CSF leakage theory by McLone and Knepper (1989) provides a compelling mechanism, proposing that the SB lesion facilitates CSF leakage and prevents formation of a sealed ventricular system, leading to reduced intracranial hydrostatic pressure and hindbrain deflation. The deflated hindbrain is thought to induce a small posterior skull fossa which cannot accommodate the cerebellar vermis and brainstem, ultimately causing their herniation through the foramen magnum. However, the ‘unified’ theory does not fully account for the broad spectrum of neurological abnormalities seen in Chiari II, most particularly the supratentorial defects. This highlights the need to elucidate other mechanisms involved in the pathogenesis of Chiari II.

To investigate the link between SB and Chiari II experimentally, we developed a novel SB-Chiari II mouse model (*Cdx2^Cre/+^;Pax3^fl/fl^*) which was used in the present study. Through caudal-body deletion of *Pax3*, we generated embryos with a genetically wild-type head but SB-affected lower body. Indeed, *Cdx2^Cre/+^;Pax3^fl/fl^* embryos exhibit features of human Chiari II, including hindbrain herniation, reduced posterior skull development, and supratentorial defects such as cortical thinning, ventricular zone (VZ) thickening, cortical neuron heterotopia and decreased cortical neuron numbers (Clark et al., 2026). As the head is genetically wild-type in this model, these findings demonstrate that Chiari II can arise secondarily to SB, potentially via abnormal neurogenesis and/or neuronal migration.

### Brief overview of the mechanisms of mouse neurogenesis and neuronal migration

Neurogenesis in the embryonic mouse CNS relies on a balance between symmetric and asymmetric division of progenitor cells. Initially, neuroepithelial cells (NECs) resident in the ventricular zone (VZ) divide symmetrically to expand the progenitor pool, after which they transform into radial glial cells (RGCs) in the pallium or apical progenitors (APs) in the subpallium (Albert and Huttner, 2018).

In the pallium, RGCs exhibit apico-basal polarity with long basal processes extending to the basal lamina (Figure 1B) and divide symmetrically to self-renew or asymmetrically to generate basal intermediate progenitors (bIPs). bIPs then divide symmetrically to generate glutamatergic pyramidal projection neurons (Huttner and Kosodo, 2005). In the subpallium, particularly in the medial ganglionic eminences (MGEs), VZ-resident APs with varying basal process lengths (Figure 1C) divide asymmetrically to generate bIPs and somatostatin-expressing GABAergic interneurons. bIPs then delaminate into the SVZ and divide symmetrically to generate parvalbumin-expressing GABAergic interneurons (Petros et al., 2015; Llorca and Deogracias, 2022). These processes are regulated by intersecting signalling pathways involving Notch (McLaren and Butts, 2025), Wnt (Munji et al., 2011), Shh (Hayhurst et al., 2007; Dave et al., 2011), and FGF (Tiberi, Vanderhaeghen and van den Ameele, 2012), and collectively influence progenitor maintenance, proliferation, and neuronal differentiation to ensure neurons are generated in the correct numbers, time and place.

**Figure 1.**
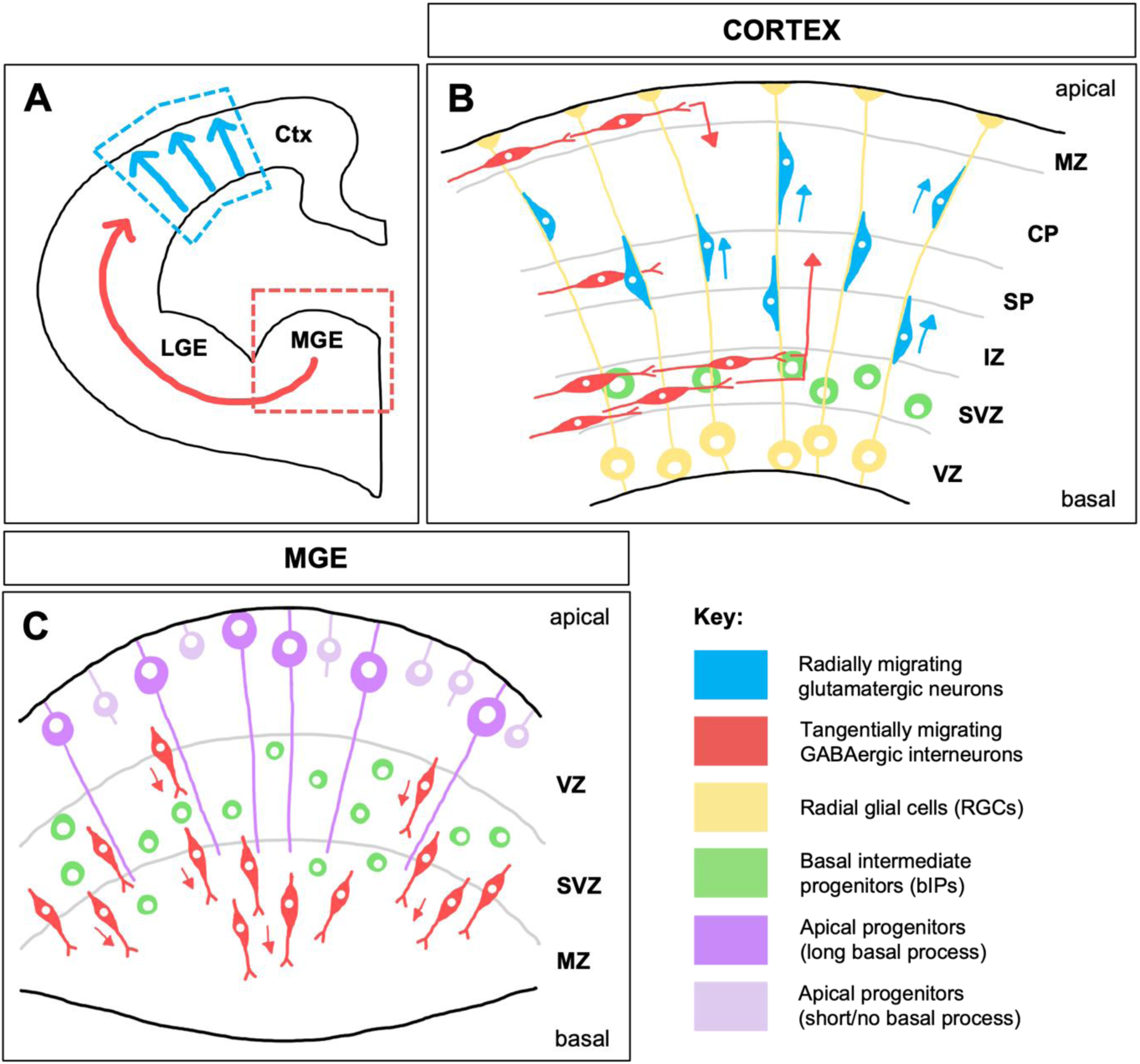
Neuron migration pathways and key cell types in mouse neurogenesis. (A) Illustration of radial (blue) and tangential (red) migration pathways. Dashed blue and red boxes are magnified in B and C respectively. (B) Illustration of neuron migration in the mouse cortex. Glutamatergic projection neurons (blue) are born in the SVZ from symmetric division of bIPs (green) and migrate radially along the basal processes of RGCs (yellow) towards the cortical plate (CP). GABAergic inhibitory interneurons (red) migrate tangentially from the MGE and enter the cortex via streams in the SVZ, subplate (SP), and marginal zone (MZ) before switching to radial migration to invade the CP. (C) Illustration of neuron migration in the mouse MGE. GABAergic inhibitory interneurons (red) are born in the VZ or SVZ from asymmetric division of apical progenitors (purple and light purple) or bIPs (green) respectively. They then migrate radially towards the MZ to exit the MGE. Ctx – cortex; IZ – intermediate zone.

Following neurogenesis, neurons undergo migration to establish the laminar organisation of the developing cortex. Glutamatergic projection neurons migrate radially along RGC basal processes into the cortical plate, following an ‘inside-out’ sequence where later-born neurons pass earlier-born neurons to occupy more superficial layers (Figure 1A,B) (Nadarajah et al., 2003). In contrast, GABAergic inhibitory interneurons initially migrate radially to exit the MGE (Figure 1C) before migrating tangentially into the cortex through specified migratory streams (Figure 1A,B) (Luhmann, Fukuda and Kilb, 2015). Upon reaching the cortex, these interneurons switch to radial migration to invade the cortical plate and acquire their laminar positions, also in an ‘inside-out’ sequence (Figure 1B) (Hu et al., 2017).

### Study hypothesis and objectives

This study aimed to investigate whether brain neurogenesis is altered in SB-Chiari II, with a hypothesis that brain neurogenesis is disrupted in SB-Chiari II and may cause the supratentorial defects of Chiari II. Using the SB-Chiari II mouse model, cell proliferation and cell cycle dynamics were assessed in the cortex and MGE of E11.5 control and *Cdx2^Cre/+^;Pax3^fl/fl^* embryos, whilst cell cycle exit was assessed in the MGE of E12.5 control and *Cdx2^Cre/+^;Pax3^fl/fl^* embryos. No statistically significant differences were detected in any parameters between control and SB-Chiari II cortex or MGEs. However, non-significant trends tentatively indicate higher cell proliferation rates in the SB-Chiari II MGE as well as a potential shift in cell cycle dynamics in the SB-Chiari II cortices, the latter being demonstrated by a higher mitotic index. Further work is required to validate these findings and elucidate whether these changes become more evident at later stages of brain development. From this study, our results suggest that early brain neurogenesis remains unaltered in SB-Chiari II and therefore may not fully account for the supratentorial defects of Chiari II.

## RESULTS

Control (non-SB) and *Cdx2^Cre/+^;Pax3^fl/fl^* (SB-Chiari II) embryos were collected at E11.5 and E12.5 to investigate whether brain neurogenesis is altered in SB-Chiari II. These stages were chosen as coinciding with the early period of mouse brain neurogenesis, which extends from E10.5 to E18-19.5 (Stepien, Vaid and Huttner, 2021). Additionally, extensive progenitor proliferation and division is known to begin around E11.5 (Chen et al., 2017), making this a useful developmental timepoint at which differences in brain neurogenesis between control and SB-Chiari II embryos may first become apparent.

### Early neurogenesis progresses normally in SB-Chiari II MGEs

Drawing on the supratentorial defects present in both human and mouse SB-Chiari II (Clark et al., 2026), we hypothesised that abnormal neurogenesis is a driver of the Chiari II malformation. We first examined whether neurogenesis is disrupted in the MGEs of E11.5 SB-Chiari II embryos. Immunohistochemistry for the proliferation markers Ki67 and phospho-histone H3 (PHH3) in addition to DAPI staining were performed on coronal cryosections of E11.5 control and SB-Chiari II forebrains which contained the MGEs (Figure 2A-J). Notably, SB-Chiari II MGEs appear compressed against one another (Figure 2B,G-J) when compared to control MGEs (Figure 2A,C-F). This morphological feature was consistently observed in E11.5 SB-Chiari II forebrain cryosections around the mid anterior-posterior level of the MGEs and was thus used as an anatomical landmark to select SB-Chiari II cryosections at similar anterior-posterior levels for cell cycle analyses.

**Figure 2.**
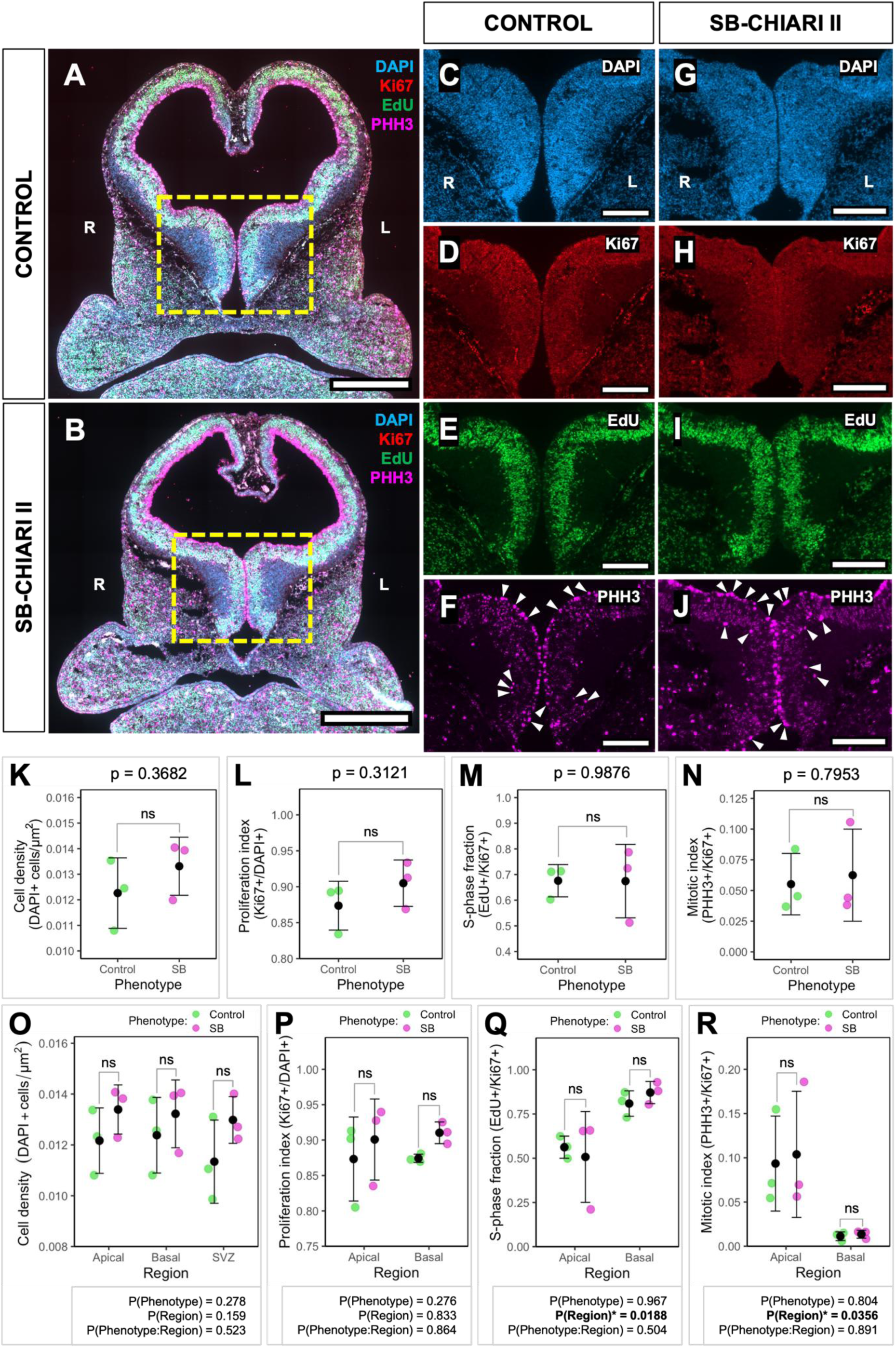
Analysis of cell density and cell cycle dynamics in the MGEs of E11.5 control and SB-Chiari II embryos. (**A,B**) Representative coronal cryosections of control (A) and SB-Chiari II (B) forebrains stained for DAPI (blue), Ki67 (red), EdU (green), and PHH3 (magenta). MGEs (dashed yellow boxes) are magnified and shown in single channels in (**C-F**) (control) and (**G-J**) (SB-Chiari II). Arrowheads in F and J indicate PHH3+ cells in late G2/M-phase – cells with speckled PHH3 staining were excluded from PHH3+ counts as these are cells in interphase. R and L denote anatomical right and left respectively. Scale bars = 500 μm in A-B; 200 μm in C-J. (**K-N**) Side- and region-pooled quantification of cell density (K), proliferation index (L), S-phase fraction (M), and mitotic index (N) in the MGEs of control and SB-Chiari II embryos (n=3 per phenotype). Welch’s t-test showed no significant differences between phenotypes in any measurement. (**O-R**) Side-pooled quantification of cell density (O), proliferation index (P), S-phase fraction (Q), and mitotic index (R) in apical VZ, basal VZ, and, where applicable, SVZ regions of the MGE in control and SB-Chiari II embryos (n=3 per phenotype). Two-way mixed ANOVA indicated no significant effect of phenotype and no significant interactions between phenotype and region in any measurement. A significant effect of region was detected in S-phase fraction and mitotic index only.

For quantitative analysis of neurogenesis, cell density and cell cycle parameters were calculated as shown in Table 1. Three-way mixed ANOVA analyses indicated no left-right differences in any measurement in control and SB-Chiari II MGEs (Supplementary Figure 1). Thus, left and right measurements were pooled in follow-up analyses to focus on whether cell density and cell cycle dynamics differ depending on phenotype and region.

**Table 1.** Quantification of cell density and cell cycle parameters.

| **Measure** | **Method** | **Information gained** |
|---|---|---|
| Cell density (cells/μm<sup>2</sup>) | DAPI+ cells / sampled area | Total number of cells in a sampled area |
| Proliferation index | Ki67+ cells / DAPI+ cells | Proportion of actively cycling / proliferating cells out of all cells in a sampled area |
| S-phase fraction | EdU+ cells / Ki67+ cells | Proportion of proliferating cells which entered S-phase within the 15 min EdU pulse |
| Mitotic index | PHH3+ cells / Ki67+ cells | Proportion of proliferating cells which are in late G2/M-phase |
| Cell cycle exit fraction (%) | (EdU+;Ki67- cells / EdU+ cells)*100 | Percentage of previously proliferating cells which have since exited the cell cycle |

To directly compare whether cell density, proliferation index, S-phase fraction, and mitotic index differed between control and SB-Chiari II MGEs, measurements from all sampled areas in the MGEs of each embryo were combined to form region-pooled datasets. Although average cell density and proliferation index were slightly higher in SB-Chiari II MGEs, which initially suggested that more cells may be proliferating in SB-Chiari II MGEs, these differences not statistically significant. Similarly, no significant differences between control and SB-Chiari II MGEs were detected in S-phase fraction or mitotic index (Figure 2K-N). To assess whether regional differences were masked in the pooled analysis, side-pooled datasets were then analysed by two-way mixed ANOVA. No significant effect of phenotype and significant interactions between phenotype and region were detected in any measurement. Interestingly, however, a significant effect of region was observed in S-phase fraction and mitotic index. In both control and SB-Chiari II MGEs, a higher proportion of cells in or just after S-phase were present in the basal VZ (p=0.0188), while a higher proportion of late G2/M-phase cells were present in the apical VZ (p=0.0356) (Figure 2O-R). This indicated that regional patterns of neurogenesis in the apical and basal VZ were not altered in SB-Chiari II MGEs.

Following this, we examined whether cell cycle exit was altered in SB-Chiari II MGEs. To this end, immunohistochemistry staining for Ki67 and fluorescence staining for EdU were performed on coronal cryosections of E12.5 control and SB-Chiari II forebrains subjected to a 24-hour EdU pulse beginning at E11.5 *in utero* (Figure 3A-H). Cell cycle exit fraction was quantified as the percentage of EdU+/Ki67- cells out of all EdU+ cells. Two-way mixed ANOVA analyses indicated no left-right differences between control and SB-Chiari II cortices (Figure 3I). Analysis of pooled left and right measurements using Welch’s t-test indicated no significant differences in cell cycle exit fraction between control and SB-Chiari II MGEs (Figure 3J).

**Figure 3.**
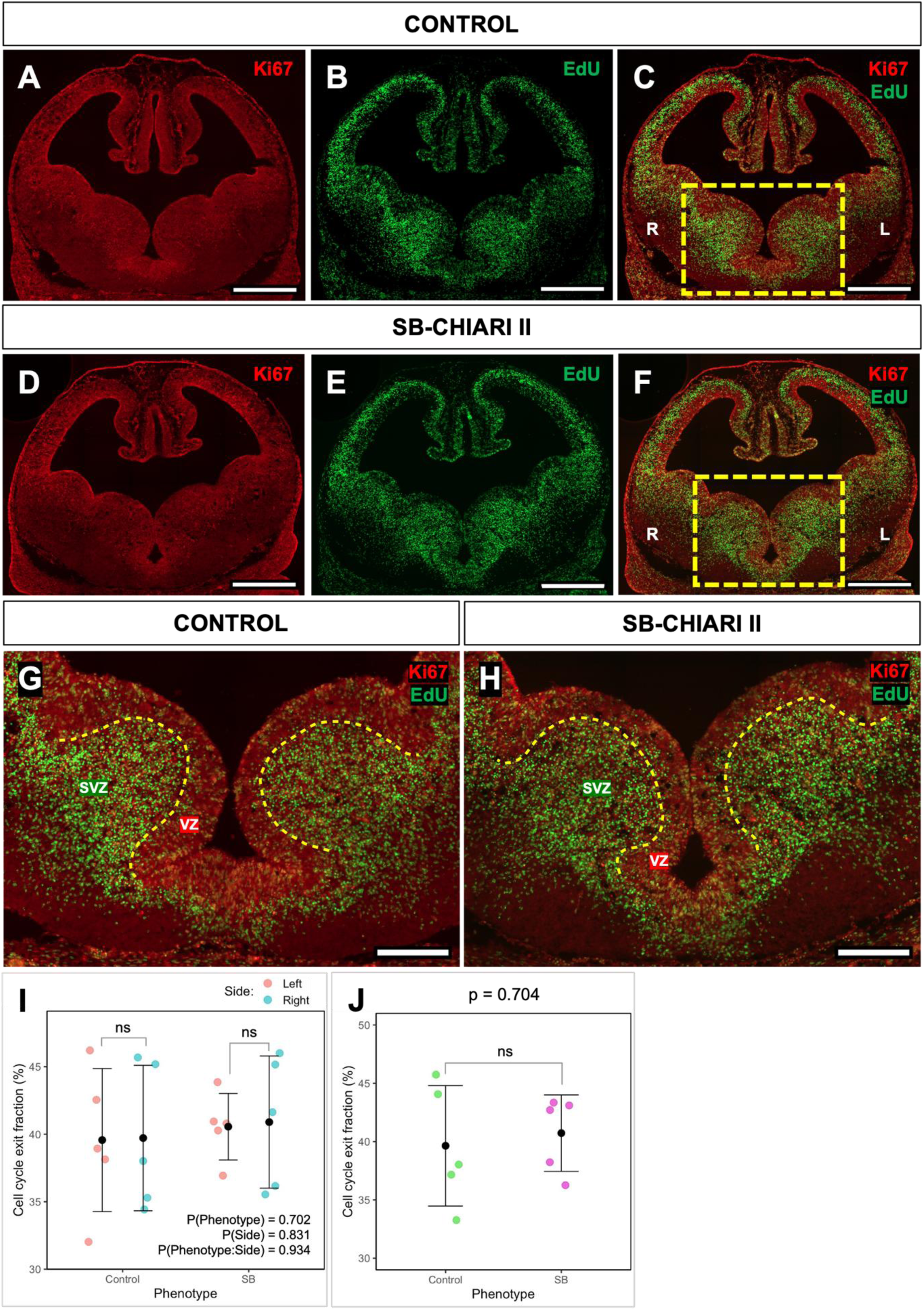
Analysis of cell cycle exit in the MGEs of E12.5 control and SB-Chiari II embryos, 24 hours after administration of EdU at E11.5. (**A-F**) Representative coronal cryosections of control (A-C) and SB-Chiari II (D-F) forebrains immunostained for Ki67 (red) and EdU (green). MGEs (dashed yellow boxes) are magnified in G and H. (**G,H**) Magnified view of control (G) and SB-Chiari II (H) MGEs. Dashed yellow lines denote the VZ-SVZ boundary. R and L denote anatomical right and left respectively. Scale bars = 500 um in A-F; 200 um in G-H. (**I,J**) Quantification of cell cycle exit fraction (% of EdU+/Ki67- cells among all EdU+ cells) in the MGEs of control and SB-Chiari II embryos (n=5 per phenotype). Two–way mixed ANOVA indicated no significant effect of side and no significant interactions between phenotype and side (I). Welch’s t-test showed no significant differences between phenotypes (J).

These findings collectively suggest that early neurogenesis proceeds normally in SB-Chiari II MGEs, as cell cycle progression and cell cycle exit fraction remain comparable to those in control MGEs, although there are indications of possible increased proliferation in SB-Chiari II MGEs.

### Early neurogenesis appears broadly preserved in SB-Chiari II cortices, although subtle changes in cell cycle dynamics may be present

As early neurogenesis appears to progress normally in the SB-Chiari II MGEs, we next investigated possible effects on neurogenesis in the developing cerebral cortex. Given that cortical neurogenesis is responsible for the generation of glutamatergic pyramidal projection neurons, which comprise ∼80% of the cortical neuron population (Shi et al., 2012), any disruption in cell proliferation or cell cycle dynamics in the cortex may be highly relevant to the supratentorial defects in Chiari II. To limit variability between the cortex and MGEs, cortical neurogenesis was assessed on the same E11.5 control and SB-Chiari II forebrain cryosections immunostained for Ki67 and PHH3 and fluorescence stained for EdU and DAPI (Figure 4A-J). Quantitative analysis by calculating cell density, proliferation index, S-phase fraction, and mitotic index was performed as described in Table 1. Two-way mixed ANOVA analyses indicated no left-right differences in any measurement in control and SB-Chiari II cortices (Supplementary Figure 2). Therefore, left and right measurements were pooled in subsequent analyses to assess whether the above measurements differed depending on phenotype.

**Figure 4.**
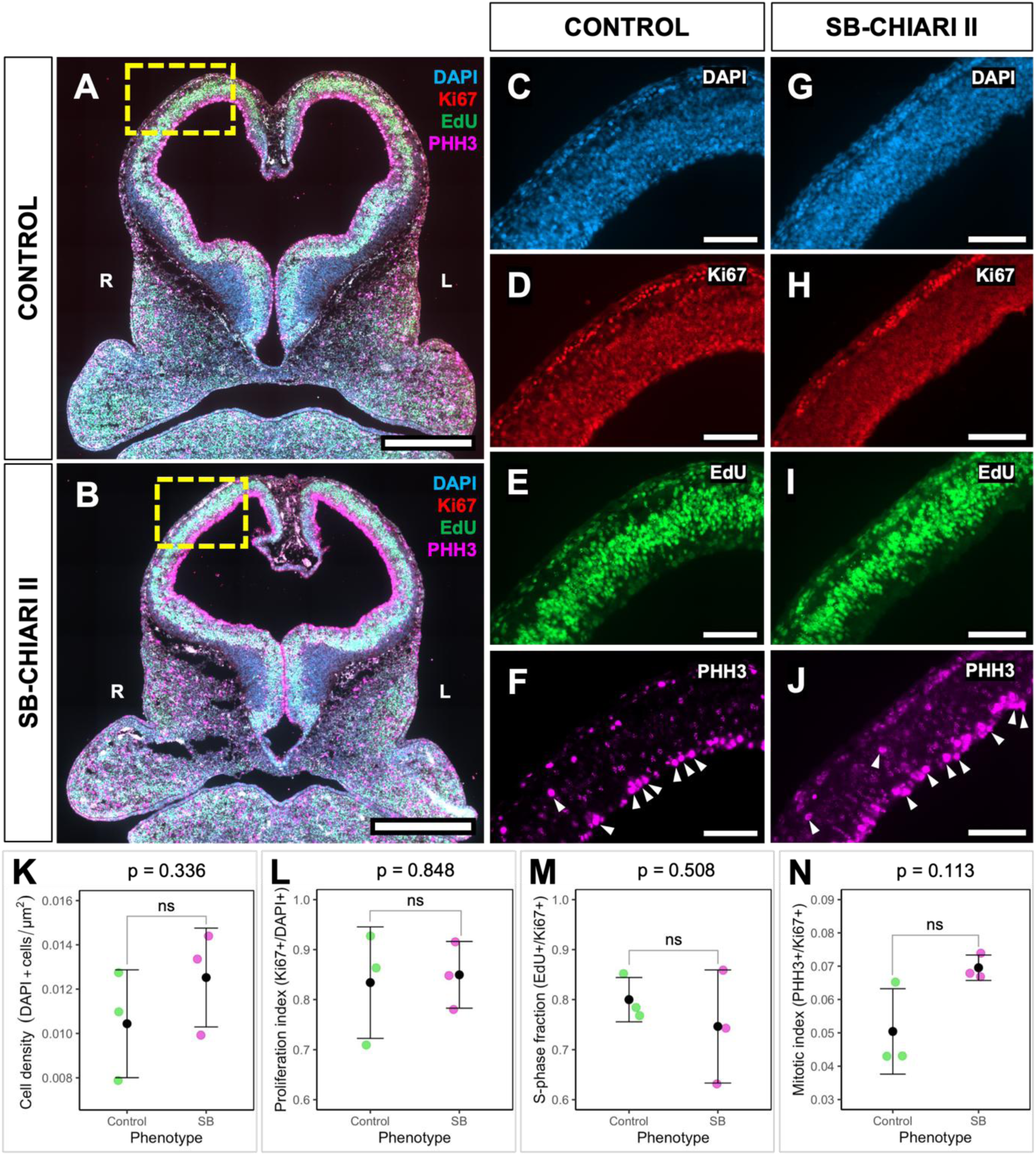
Analysis of cell density and cell cycle dynamics in the cortex of E11.5 control and SB-Chiari II embryos. (**A,B**) Representative coronal cryosections of control (A) and SB-Chiari II (B) forebrains stained for DAPI (blue), Ki67 (red), EdU (green), and PHH3 (magenta). Sections of the cortex (dashed yellow boxes) are magnified and shown in single channels in (**C-F**) (control) and (**G-J**) (SB-Chiari II). Arrowheads in F and J indicate PHH3+ cells in late G2/M-phase – cells with speckled PHH3 staining were excluded from PHH3+ counts as these are cells in interphase. R and L denote anatomical right and left respectively. Scale bars = 500 μm in A-B; 100 μm in C-J. (**K-N**) Side-pooled quantification of cell density (K), proliferation index (L), S-phase fraction (M), and mitotic index (N) in the cortex of control and SB-Chiari II embryos (n=3 per phenotype). Welch’s t-test showed no significant differences between phenotypes in any measurement. Note, however, that values for mitotic index (N) are non-overlapping between control and SB.

Analysis of side-pooled cortical datasets revealed that average cell density and mitotic index were higher in SB-Chiari II cortices when compared to those in control cortices, which initially suggested that the proportion of cells undergoing mitotic division may be higher in SB-Chiari II cortices. Nonetheless, Welch’s t-tests detected no significant differences between control and SB-Chiari II cortices in any measurement (Figure 4K-N). Notably though, despite being statistically non-significant (p=0.113), the increased mitotic index in SB-Chiari II cortices can be observed visually, with more PHH3+ cells easily seen in the SB-Chiari II cortex (Figure 4J) when compared to the control cortex (Figure 4F). This tentatively suggests a shift in SB-Chiari II cortical cell cycle dynamics where proliferating cells are arrested in late G2/M-phase or are progressing into mitosis in greater numbers (e.g. due to a shorter cell cycle). Therefore, although statistical analyses suggest that early cortical neurogenesis is broadly preserved in SB-Chiari II, subtle changes in cortical cell dynamics may only begin to emerge at this early stage and thus warrants further investigation at later stages.

## DISCUSSION

Open spina bifida (SB) is an NTD caused by failed spinal neurulation in early embryonic development. Approximately 90% of human SB cases co-present with the Chiari II malformation, which is characterised by hindbrain herniation through the foramen magnum, with additional supratentorial defects including cortical thinning, cortical neuron heterotopia, and callosal dysgenesis (McLone and Dias, 2003; Copp et al., 2015). Importantly, these supratentorial defects can persist despite reduced hindbrain herniation following fetal SB repair (Calle et al., 2020), suggesting that these defects arise early in development and are established long before surgical closure of the SB lesion.

This study investigated whether brain neurogenesis is altered in SB-Chiari II using the *Cdx2^Cre/+^;Pax3^fl/fl^* mouse model, which exhibits all the hallmarks of Chiari II brain anomalies (Clark et al., 2026). Quantification of cell proliferation and cell cycle dynamics suggested that neurogenesis progresses normally in E11.5 SB-Chiari II MGEs. Cortical neurogenesis also appears broadly preserved, although non-significant trends towards increased mitotic index suggest that subtle changes in cell cycle dynamics may be present in SB-Chiari II cortices. These findings indicate that early brain neurogenesis is not grossly disrupted in SB-Chiari II. However, as mouse neurogenesis occurs between E10.5 and E19.5 (Stepien, Vaid and Huttner, 2021), it is possible that neurogenic abnormalities accounting for the supratentorial defects of Chiari II are not yet fully detectable at E11.5 and only become more evident as neurogenesis progresses.

### Early neurogenesis proceeds normally but may be increased in SB-Chiari II MGEs

A major finding of this study was that early neurogenesis in the MGE appears to progress normally in SB-Chiari II embryos, with quantification of cell cycle parameters suggesting that cell cycle progression in SB-Chiari II embryos is comparable to that in control embryos. Supporting this, the expected apico-basal distribution of cell cycle phases was maintained in SB-Chiari II MGEs, with higher proportions of cells in or just out of S-phase in the basal VZ and higher proportions of mitotic cells in the apical VZ. This pattern is consistent with interkinetic nuclear migration (INM), a defining feature of pseudostratified neuroepithelia in which progenitor nuclei migrate basally in G1 and then apically in G2, resulting in S-phase occurring in the basal VZ and mitosis occurring at or near the apical VZ surface (Taverna and Huttner, 2010). Importantly, INM is known to depend on cell cycle progression: pharmacological arrest of neural progenitor cells (NPCs) in S-phase or G2/M-phase is reported to inhibit INM (Ueno et al., 2006), while accelerating or slowing cell cycle progression by modulating cyclin-dependent kinase expression still preserves the normal apico-basal distribution of cell cycle phases (Lange, Huttner and Calegari, 2009). Preservation of INM therefore suggests that cell cycle progression is undisturbed during early neurogenesis in SB-Chiari II MGEs.

Nevertheless, neurogenesis in SB-Chiari II MGEs may be altered in other ways. Morphologically, SB-Chiari II MGEs consistently appeared compressed against one another in the midline, with average cell density and proliferation index both being slightly higher in SB-Chiari II MGEs, although these differences were not statistically significant. Both MGE compression and MGE VZ thickening can also result from: (1) abnormal cell accumulation in the MGEs caused by delayed or defective neuron migration; or (2) reduced ventricular volume in the forebrain due to CSF leakage from the SB lesion leading to a partial ‘collapse’ which pushes the MGEs into contact. Further investigation is thus necessary to determine whether neurogenesis in SB-Chiari II MGEs is genuinely increased and assess whether neuron migration defects, particularly concerning tangential migration from the MGEs, are present in SB-Chiari II forebrains. Future work will also benefit from using embryos at later developmental stages, as neurogenesis in mice continues until E19.5 (Stepien, Vaid and Huttner, 2021). Assessing older embryos will help determine whether subtle early changes in neurogenesis become amplified over time or whether neurogenic and/or migratory defects only begin to emerge in later stages of neurogenesis.

### Possible shifts in cell cycle dynamics during neurogenesis in SB-Chiari II cortices

Statistically, no significant differences in cell density, proliferation index, S-phase fraction, or mitotic index were detected between SB-Chiari II and control cortices, suggesting that cortical neurogenesis is not overtly disrupted in E11.5 SB-Chiari II forebrains. Notably, however, the average mitotic index was higher in SB-Chiari II cortices, and the higher number of PHH3+ cells was visually apparent in cryosections of the SB-Chiari II cortex. A cautious interpretation of these findings is that they may suggest altered cortical cell cycle dynamics, such that proliferating cells are either arrested in late G2/M-phase, or instead enter mitosis and undergo mitotic division more frequently. The former may reflect delayed cell cycle progression where cortical progenitors are not dividing at the normal rate, therefore potentially delaying progenitor turnover and slowing neurogenesis. Prolonged progenitor retention at the ventricular surface can in turn contribute to VZ thickening, a recognised feature of Chiari II in both human (Masse et al., 2023) and mouse SB brains (Clark et al., 2026). Conversely, the latter may indicate accelerated progenitor progression into mitosis and, subsequently, accelerated cell cycle progression. This could likewise contribute to VZ thickening through accumulation of daughter cells at the apical ventricular surface.

### Cell cycle exit fraction in control and SB-Chiari II

Our analysis of cell cycle exit in the MGE revealed no statistically significant differences between E12.5 SB-Chiari II and control MGEs, lending further support to our proposition that early neurogenesis progresses normally in SB-Chiari II MGEs. We were unable to assess cell cycle exit in the cortex due to poor Ki67 immunohistochemistry staining in this region. Investigating cortical cell cycle exit should therefore be a priority in future studies, as this would complement our mitotic index findings and provide a more comprehensive insight into cortical cell cycle dynamics in SB-Chiari II. For instance, reduced cell cycle exit could suggest prolonged retention of cortical progenitors in the cell cycle. Together with the higher average mitotic index in SB-Chiari II cortices, this could reflect prolonged progression through the late G2/M-phase. Conversely, increased cell cycle exit, coupled with accelerated progenitor progression into mitosis, could indicate a premature shift towards neurogenic divisions, potentially causing premature exhaustion of the AP pool and ultimately restricting neuronal output in the SB-Chiari II cortex. This would be consistent with cortical thinning in later developmental stages, another feature of Chiari II in both human (Fietz et al., 2020) and mouse SB brains (Clark et al., 2026).

Indeed, a similar relationship between premature progenitor cell cycle exit and cortical defects has been described in an *ASPM*-knockout mouse model of microcephaly. In this model, cortical thinning and loss of later-born neurons in the more superficial cortical layers were linked to premature NPC cell cycle exit (Capecchi and Pozner, 2015). NPCs in mutant cortices exhibited altered division patterns as neurogenesis progressed, with a shift from asymmetric divisions generating one progenitor cell and one neuron each at E12.5 to symmetric neurogenic divisions generating two neurons each by E14.5. Both types of neurogenic divisions were found to always occur at the expense of symmetric proliferative divisions. These alterations ultimately deplete the AP pool and lead to the aforementioned cortical defects.

### Study limitations

Several limitations of this study must be acknowledged. First, the small sample size reduced statistical power of the cell cycle analyses and may have caused subtle phenotype-dependent differences to be missed. Post-hoc power calculations confirmed that the current dataset had low statistical power, largely below 15% (Supplementary Table 1). Increasing sample size in future experiments, perhaps by 15-20 additional embryos for each phenotype, will be crucial in improving statistical power and allowing more definitive conclusions to be drawn.

A second limitation was the difficulty in precisely matching the anterior-posterior level of analysed sections between embryos. The absence of a definitive anterior-posterior landmark and slight differences in embedding orientation may have introduced variability between analysed sections and reduced the accuracy of regional comparisons. In future experiments, using an MGE-specific progenitor zone marker such as Nkx2.1, combined with an all-encompassing approach where all consecutive Nkx2.1+ sections are analysed, would improve standardisation across embryos and provide a more robust assessment of neurogenesis in the MGE VZ along the anterior-posterior axis.

A final limitation was the pooling of control embryos from the three non-SB genotypes that result from the mating: *Cdx2^Cre/+^;Pax3^fl/+^* x *Cdx2^+/+^;Pax3^fl/fl^*. In particular, the *Cdx2^Cre/+^;Pax3^fl/+^* offspring genotype (1/3 of all non-SB embryos) is heterozygous for *Pax3* loss in the lower body and could exhibit a minor phenotype, although this is not expected to affect the brain. Future work should analyse the three non-Cre genotypes individually, to confirm whether they all show normal brain neurogenesis, as assumed in this study.

## CONCLUSION

This study provides preliminary evidence that early brain neurogenesis is not grossly disrupted in the *Cdx2^Cre/+^;Pax3^fl/fl^* SB-Chiari II mouse model of SB-Chiari II. Cell proliferation, cell cycle progression, and cell cycle exit in SB-Chiari II MGEs all appear comparable to those in control MGEs, although there are clues pointing to possibly increased progenitor proliferation in SB-Chiari II embryos. Cortical neurogenesis in SB-Chiari II also seems broadly preserved, although the notable but statistically non-significant increase in average mitotic index suggests that modest alterations in cortical cell cycle dynamics may be emerging at this early stage of neurogenesis. Together, these findings suggest that the supratentorial defects of Chiari II are unlikely to arise solely from defects in early neurogenesis, and may instead be caused by neurogenic defects that emerge more clearly at later stages of neurogenesis. Additionally defects of neuronal migration may occur, and will require lineage analysis at successive developmental stages for evaluation. Further investigations are essential to validate and extend these findings, and will be potentially valuable in identifying future therapeutic avenues for minimising the supratentorial defects in SB-Chiari II.

## MATERIALS AND METHODS

### Mouse procedures

Mouse work was carried out in accordance with the UK Animals (Scientific Procedures) Act 1986 and the National Centre for the 3R’s Responsibility in the Use of Animals for Medical Research (2019). Male *Cdx2^Cre/+^* mice were purchased from the Jackson laboratory (#009350) (Hinoi et al., 2007) and mated with C57BL/6J females to maintain a *Cdx2^Cre/+^* population. *Pax3^fl/+^* mice were provided by the Pasteur Institute (Paris) and intercrossed to generate *Pax3^fl/fl^* offspring. *Cdx2^Cre/+^* and *Pax3^fl/fl^* mice were mated to generate *Cdx2^Cre/+^;Pax3^fl/+^* males, which were then mated with *Cdx2^+/+^;Pax3^fl/fl^* females to obtain experimental litters with four offspring genotypes. *Cdx2^Cre/+^;Pax3^fl/fl^* embryos served as the SB-Chiari II model, while *Cdx2^Cre/+^;Pax3^fl/+^, Cdx2^+/+^;Pax3^fl/fl^,* and *Cdx2^+/+^;Pax3^fl/+^* embryos were pooled as controls.

Matings were set up overnight, with midday on the day of finding a copulation plug designated as E0.5. For EdU labelling, 5 mg/mL EdU (Invitrogen: C10337) was prepared in 1X phosphate buffered saline (PBS; Thermo Fisher Scientific: BR0014G) and pregnant dams received an intraperitoneal injection of 10 μL/g body weight at E11.5. For cell cycle analyses, dams were culled after 15 minutes by cervical dislocation and death was confirmed by severing the femoral artery. For cell cycle exit analyses, dams were culled 24 hours post-injection. Embryos were dissected from the uterus in Dulbecco’s Modified Eagle’s Medium (DMEM; Gibco: 42430025) containing 10% fetal bovine serum (Sigma Aldrich: F9665), washed with 1X PBS, and fixed in 4% paraformaldehyde (Sigma Aldrich: P6148) in 1X PBS at 4°C overnight. Yolk sacs were washed with 1X PBS and stored individually for genotyping.

### Cryosection preparation

Fixed embryos were washed with 1X PBS and dehydrated in increments of 10%, 20%, and 30% sucrose in 1X PBS, with each increment done overnight at 4°C. Embryos heads were isolated by pinching superior to the forelimb bud using fine watchmaker’s forceps, patted dry, and placed in embedding moulds filled with OCT (Optimal Cutting Temperature; CellPath: KMA-0100-00A). Embryo heads were oriented into a ‘face down’ position to facilitate coronal sectioning, frozen on dry ice, and stored at -80°C. Cryosections were prepared using a Bright cryostat at 15 μm thickness, mounted on SuperFrost Plus^TM^ slides (Avantor: 631-0108), and stored at -80°C.

### Immunohistochemistry and EdU detection

For antigen retrieval, cryosection slides were submerged in antigen retrieval solution (pH 6.0) (2.94 g sodium citrate (Sigma Aldrich: BCCH8027), 500 μL Tween® 20 (Sigma Aldrich: P7949), 1 L MiliQ water) and heated to 120°C in a decloaking chamber for 45 min. Slides were washed with 1X PBS for 1×2 min and blocked in 1% sheep serum blocking buffer (100 μL heat-inactivated sheep serum (Sigma Aldrich: S2263), 100 μL 10% Triton^TM^ X-100 (Sigma Aldrich: T8787), 10 mL 1X PBS) for 1 h at room temperature (RT). Afterwards, slides were incubated at 4°C overnight with rat anti-Ki67 (1:200; Invitrogen: 14-5698-82) and rabbit anti-PHH3 (1:200; Cell Signalling Technologies: 53348S) primary antibodies in blocking buffer.

The next day, slides were washed with 1X PBS for 3×5 min and EdU Click-iT^TM^ staining (Thermo Fisher Scientific: C10337) was performed according to the manufacturer’s instructions. Slides were then washed with 1X PBS for 3×5 min and incubated for 1 h at RT with Alexa Fluor^TM^ 647 chicken anti-rat (1:500; Invitrogen: A21472) and Alexa Fluor^TM^ 568 donkey anti-rabbit (1:500; Invitrogen: A10042) secondary antibodies in blocking buffer. After secondary antibody incubation, slides were washed with 1X PBS for 3×5 min and counterstained with DAPI (4’,6-diamidino-2-phenylindole) (Severn Biotech: 30-45-01) in 1X PBS (1:5000) for 10 min at RT, following which slides were washed with 1X PBS for 3×5 min. To reduce autofluorescence, 0.1% Sudan black (Sigma Aldrich: 199664) in 70% ethanol was applied for 10 min at RT, followed by 5×5 min washes with 1X PBS. Slides were mounted in ProLong Gold anti-fade reagent (Invitrogen: P36934) under coverslips, sealed with nail polish, and stored at 4°C in the dark.

### Image analysis

Images were acquired using a Zeiss Observer microscope and analysed in Fiji (ImageJ v2.16.0/1.54r). Sections were selected for analysis based on overall quality, symmetry, and presence of MGEs.

For cell cycle analyses, cell counting was performed in the left and right cortex and in both MGEs of selected E11.5 sections. Ki67+, PHH3+, EdU+, and DAPI+ cells were counted manually in separate channels using a sampling method, and the area of each sampled region was measured and retained for normalisation. The sampling method was as follows: in the cortex, two regions of approximately equal area were defined in each hemisphere (Figure 5A), while in the MGE, each MGE was sub-divided into eight sectors of approximately equal area numbered 1-8 in a lateral-to-medial sequence and cells were counted in odd-numbered sectors only (1,3,5,7). To improve spatial resolution of MGE counts, the VZ and SVZ of each MGE were defined based on the distribution of Ki67+ and EdU+ cells, with the VZ identified by high Ki67+ and EdU+ cell density. The VZ was then divided longitudinally into apical and basal compartments (Figure 5B).

**Figure 5.**
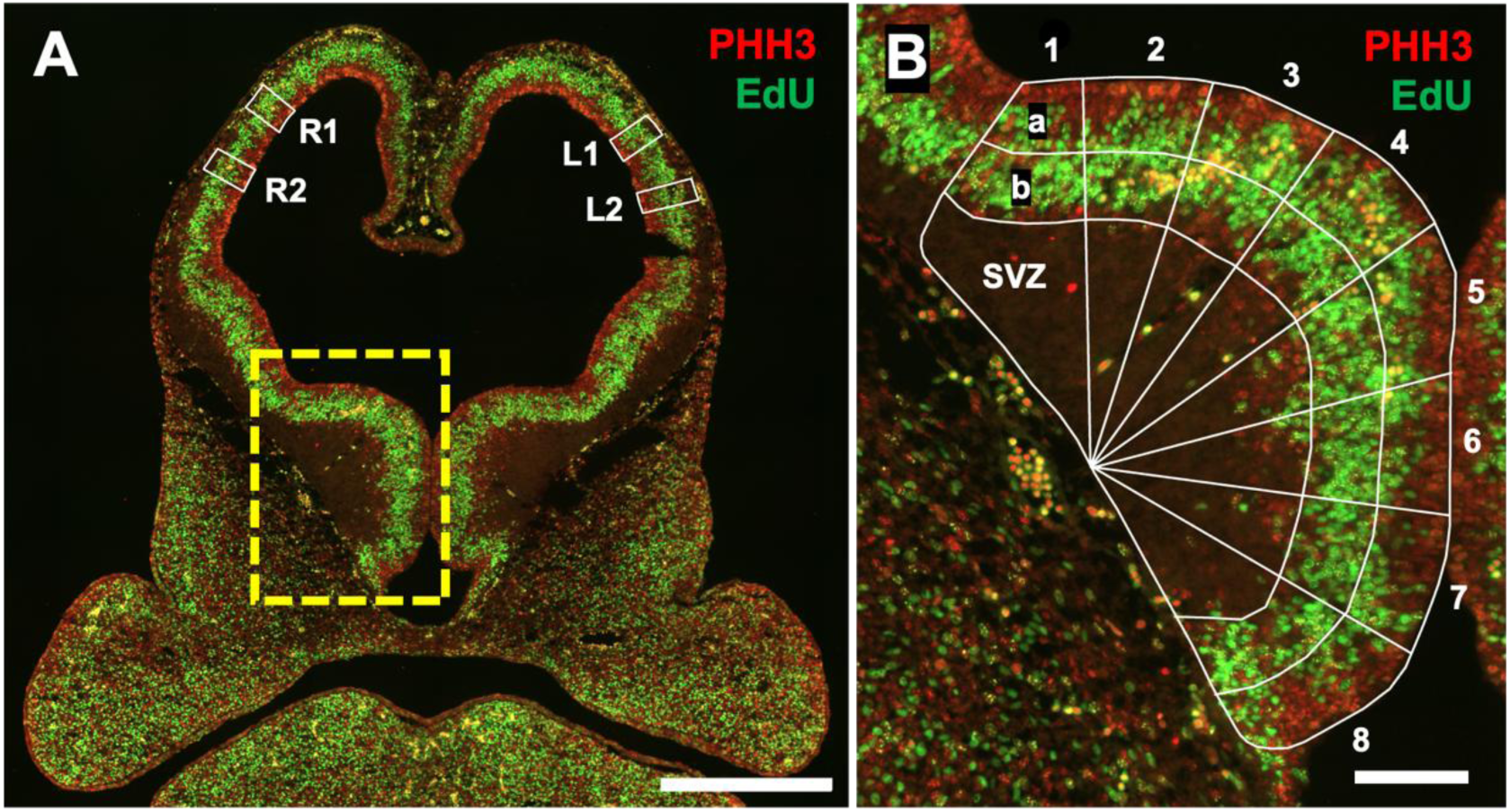
Sampling regions for cell counting. (A) Coronal cryosection of E11.5 control forebrain immunostained for EdU (green) and Ki67 (red). White boxes denote cortical sampling regions in the right (R1,R2) and left (L1,L2) hemispheres. The right MGE (dashed yellow box) is magnified in B. (B) Magnified view of the right MGE sub-divided into eight sectors (1-8) and into apical VZ (a), basal VZ (b), and SVZ compartments. These sub-divisions are mirrored in the left MGE.

For cell cycle exit analyses, cell counting was performed in the left and right MGEs of selected E12.5 sections. EdU+ and EdU+/Ki67- cells were counted manually using the sampling method as above, after which the total number of EdU+/Ki67- cells was divided by the total number of EdU+ cells to yield the percentage of cells which had exited the cell cycle.

### Statistical analysis

Statistical tests and graph preparations were carried out using RStudio v.2026.01.1+403 and the base, stats, readxl, dplyr, tidyr, and ggplot2 packages. Scripts are available upon request.

## ACKNOWLEDGEMENTS

The authors are grateful to Dawn Savery for valuable assistance with mouse strains. This work was funded by the Medical Research Council (grant UKRI2551), Great Ormond Street Hospital Charity (grant V4918) and the Bo Hjelt Spina Bifida Foundation.

## SUPPLEMENTARY INFORMATION

**Supplementary Figure 1.**
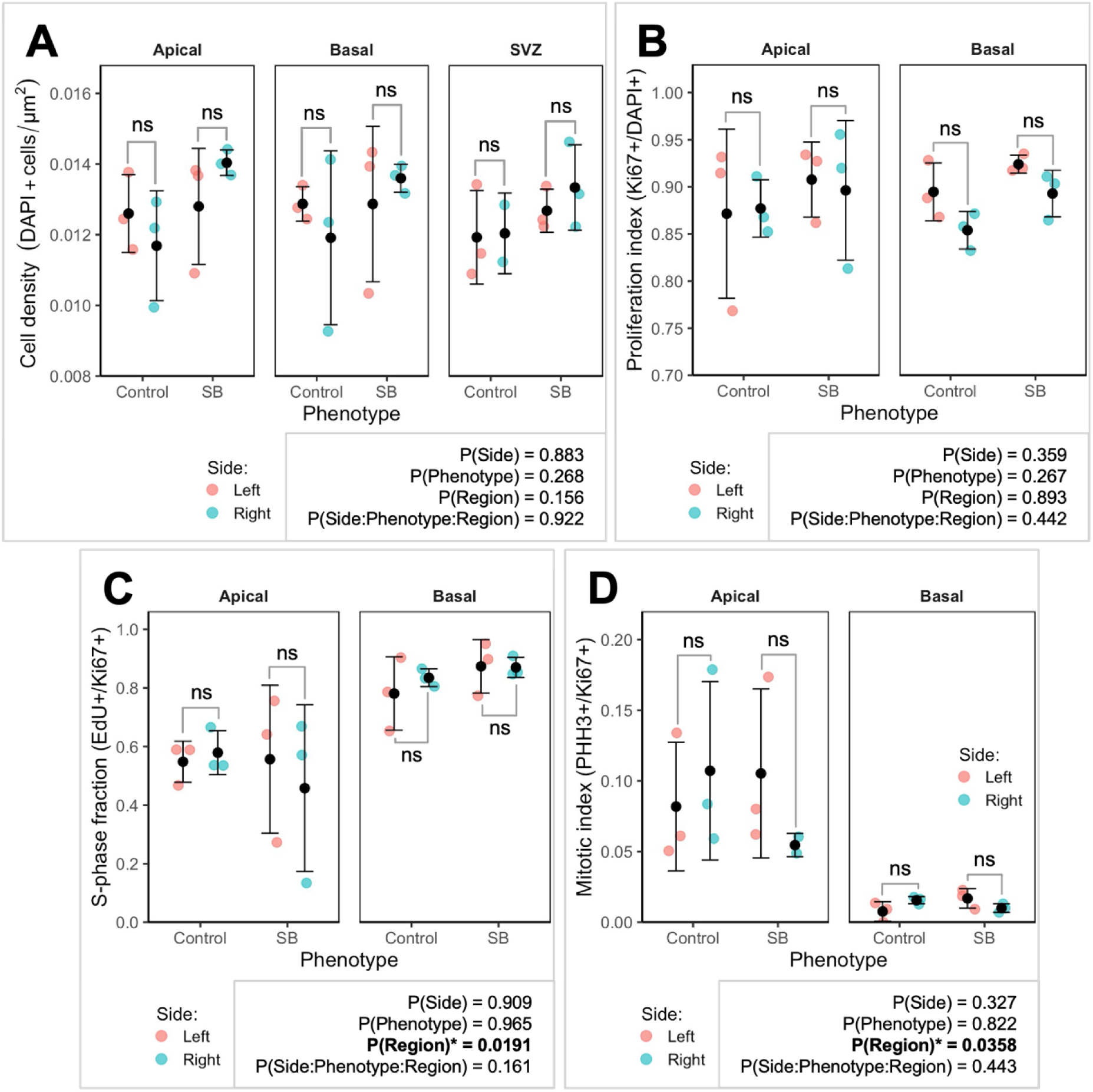
No significant left-right differences in cell density or cell cycle dynamics in the MGEs of E11.5 control and SB-Chiari II embryos. (**A-D**) Quantification of cell density (A), proliferation index (B), S-phase fraction (C), and mitotic index (D) in apical VZ, basal VZ, and, where applicable, SVZ regions of the MGE in control and SB-Chiari II embryos (n=3 per phenotype). Data from the left and right sides are shown separately. Three–way mixed ANOVA indicated no significant effect of side and no significant interactions between side, phenotype, and region in any measurement. A significant effect of region between apical and basal VZ compartments was detected in S-phase fraction and mitotic index only.

**Supplementary Figure 2.**
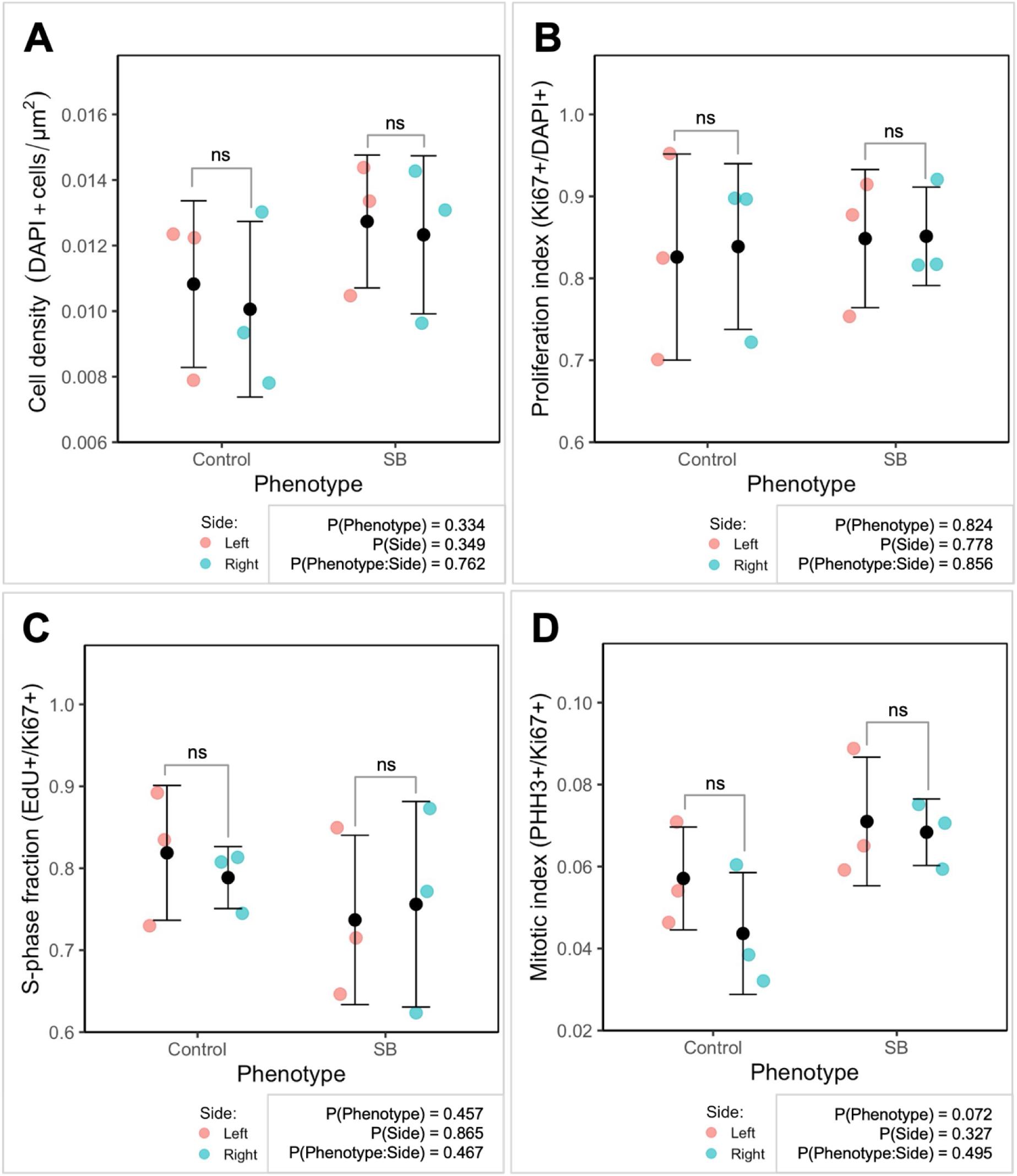
No significant left-right differences in cell density or cell cycle dynamics in the cortex of E11.5 control and SB-Chiari II embryos. (**A-D**) Quantification of cell density (A), proliferation index (B), S-phase fraction (C), and mitotic index (D) in the cortex of control and SB-Chiari II embryos (n=3 per phenotype). Data from the left and right hemispheres are shown separately. Two–way mixed ANOVA indicated no significant effect of side and no significant interactions between phenotype and side in any measurement.

**Supplementary Table 1.**
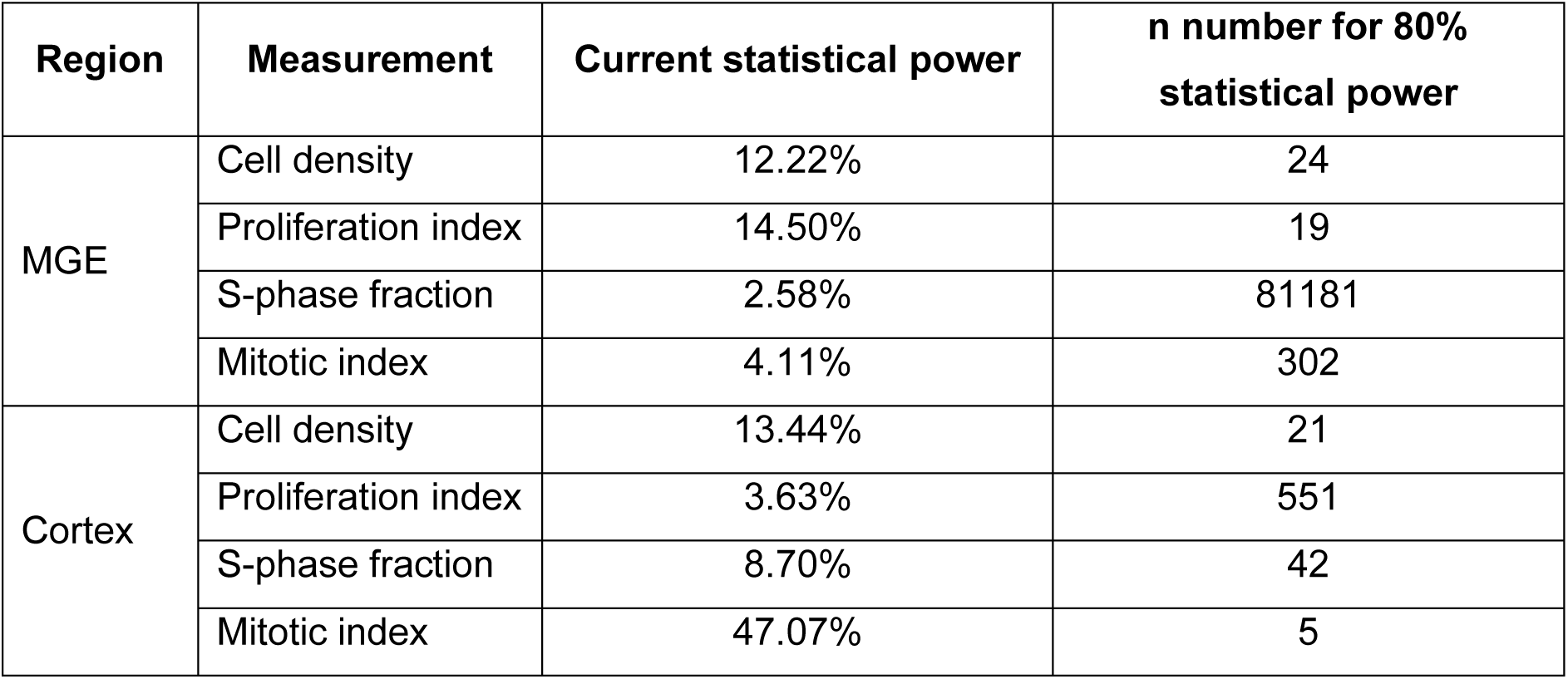
Power calculations for side- and region-pooled cortex and MGE cell cycle dynamics datasets. n-number for 80% statistical power is rounded up to the nearest whole number and indicates minimum sample size required for each phenotype to achieve 80% statistical power.

| **Region** | **Measurement** | **Current statistical power** | **n number for 80% statistical power** |
|---|---|---|---|
| MGE | Cell density | 12.22% | 24 |
|  | Proliferation index | 14.50% | 19 |
|  | S-phase fraction | 2.58% | 81181 |
|  | Mitotic index | 4.11% | 302 |
| Cortex | Cell density | 13.44% | 21 |
|  | Proliferation index | 3.63% | 551 |
|  | S-phase fraction | 8.70% | 42 |
|  | Mitotic index | 47.07% | 5 |

## Notes

### Competing Interest Statement

The authors have declared no competing interest.

